# A Programmable Proof-of-Concept Workflow for On-Demand CRISPR–crRNA Sequence-to-Detection Assays

**DOI:** 10.64898/2026.12.11.773358

**Authors:** Elaine Jarvis, Colin Price, Chelsey A. Smith, Kyle Scheel, Phil Davis, Joseph Russell, Jasmine Hershewe, Rachel Ginther, Julie L. Lucas, Richard Winegar

**Author notes:** **Abbreviations:** crRNA – CRISPR RNA; pRNA – parent RNA, as printed from an oligosynthesizer; RNP – Ribonucleoprotein; CasCADE – Cas-CRISPR Automated Design and Evaluation; ICECAP-Q – Immobilized CRISPR Enriches Captures Target Pathogens - Qubit; MVA – Modified Vaccinia Ankara virus; WNV – West Nile Virus.

## Abstract

We describe a programmable workflow for rapid generation and preliminary evaluation of CRISPR-crRNA detection assays. Based on measured durations of individual workflow components, the sequence-to-detection process is projected to be achievable within approximately one week. The pipeline integrates a target-agnostic guide design tool (CasCADE), benchtop synthesis of long RNAs from which crRNAs are excised, and a bead-based capture chemistry (ICECAP-Q) that quantifies bound nucleic acid with a fluorescent dye readout. We implemented both RNase H–mediated and hammerhead ribozyme self-cleavage strategies for crRNA release and evaluated activity with Cas12 (DNA) and Cas13 (RNA) assays. Proof-of-concept studies detected synthetic marker DNA (PhiX), Modified Vaccinia Ankara RNA, and two simulated “emerging biothreat” targets with limited detectable signal in negative or off-target controls. While the overall one-week turnaround reflects a best-case integration of individual steps, dominated by oligosynthesis kit provisioning, the laboratory steps complete within two days. This capture-based detection mode provides a practical alternative to collateral-cleavage CRISPR diagnostics and can be adapted for biosurveillance scenarios where rapid assay development is essential.

## 1. Introduction

The emergence of new pathogens and the growing threat of engineered bioweapons has created a new urgency for rapid, reliable sequence-to-detection methodologies. The convergence of more frequent zoonotic spillovers, advances in synthetic biology, and the potential for intentional misuse of biotechnology has heightened global concern over biological threats to public health, agriculture, and national security [1–3].

Following the 2001 Amerithrax attacks, the U.S. Institute of Medicine emphasized that rapid outbreak detection is essential for effective response [4]. This challenge was highlighted again during the early COVID-19 pandemic, when initial SARS-CoV-2 qRT-PCR assays were rapidly developed but relied heavily on prior knowledge of related coronaviruses for target selection and validation [5]. Further, recent Ebola outbreaks have demonstrated the risks associated with reliance on existing assays and limited specimen access, underscoring the need for sequence-driven diagnostic development strategies that can rapidly adapt to novel pathogens [6,7].

Conventional diagnostic platforms such as PCR remain an important tool for pathogen detection but generally require predefined genomic targets and substantial assay development and validation efforts [8]. As naturally emerging and engineered pathogens diverge from known reference strains, fixed-target diagnostics become increasingly vulnerable to failure. Although sequencing offers a more agnostic alternative, it remains dependent on reference databases and is often impractical for large-scale deployment [9]. These limitations highlight the need for rapidly deployable molecular detection systems capable of adapting to newly identified genetic targets in real time.

Here, we describe an on-demand CRISPR-based assay development workflow that progresses from target sequence to candidate detection assay generation in approximately one week. The principal innovation of this work is the integration of computational guide design, benchtop nucleic-acid synthesis, rapid crRNA generation, and functional assay screening into a unified workflow (Figure 1) [10]. Unlike conventional CRISPR assay development, which often depends on externally synthesized guide RNAs and iterative assay optimization cycles, this approach enables local generation and evaluation of candidate crRNAs directly from sequence information and can proceed in parallel with positive-control synthesis.

**Figure 1.**
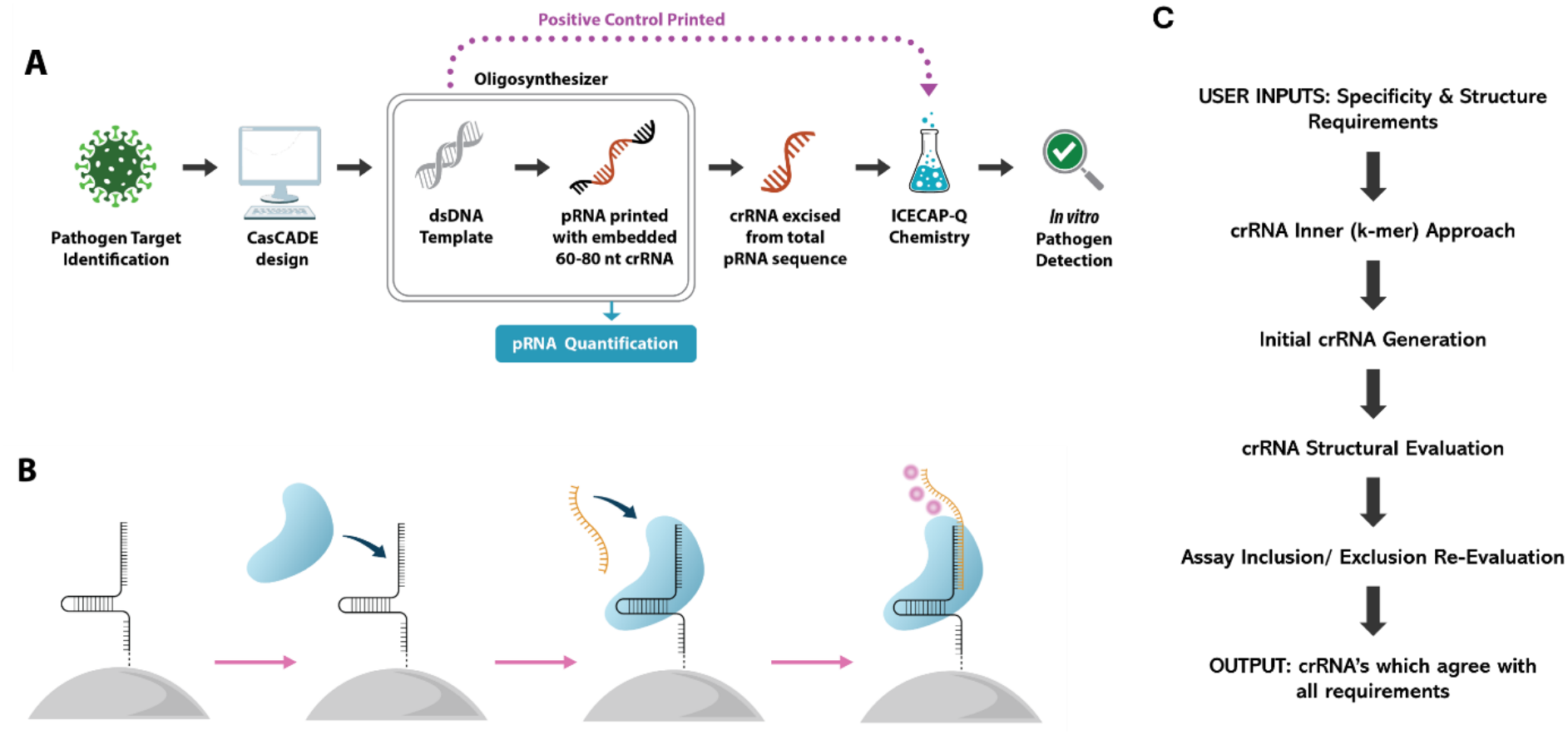
Workflow for On-Demand CRISPR–crRNA Sequence-to-Detection Assay Development. (A) Overview of the CRISPR-crRNA assay development workflow from pathogen target sequence identification through in vitro molecular detection; pRNA = full length parent RNA as printed by the oligosynthesizer; crRNA = CRISPR RNA. (B) ICECAP-Q detection chemistry: crRNA is bound to a bead, dead Cas enzyme complexes to the crRNA, target genomic material binds to the Cas/ crRNA complex, the bound target material is detected with fluorescent Qubit dye (C) CasCADE CRISPR RNA (crRNA) design pipeline.

For the purposes of this study, ICECAP-Q was selected as a rapid assay chemistry capable of evaluating newly generated crRNAs using a simple endpoint workflow. In contrast to enzyme amplified readouts such as DETECTR (Cas12) and SHERLOCK (Cas13), which exploit trans cleavage to boost signal, our ICECAP-Q approach uses an enzymatically deactivated Cas (dCas) crRNA bead-based capture complex and Qubit dye based quantitation, prioritizing wash-based specificity and probe-free workflow simplicity (Figure 1B) [11–12]. Because the primary objective was to demonstrate assay configurability rather than to optimize analytical sensitivity, the streamlined ICECAP-Q format enabled efficient screening and validation of candidate crRNAs generated through the sequence-to-detection pipeline. While this approach is likely less sensitive than enzymatically amplified CRISPR assays, it offered distinct advantages including single endpoint data generation, instrument flexibility, and simplified chemistry.

## 2. Methods

Unless otherwise indicated, proof-of-concept experiments were performed using technical triplicates. No formal statistical comparisons were performed because the study was designed to demonstrate workflow feasibility rather than analytical validation.

### 2.1. crRNA design and synthesis

crRNAs were designed using the CasCADE crRNA design pipeline [10]. Three or more crRNAs were designed per target and then down-selected based on satisfying the following criteria: conserved scaffold structure, high predicted target specificity, 40-60% GC content, and minimal predicted free-energy characteristics. CasCADE calculates both gRNA free energy and folding structure and prioritizes candidates with the minimum predicted free-energy values while excluding candidates that disrupt the required scaffold structure [10]. A Cap precursor sequence was added to the front of the design as required by the Telesis Bio BioXp 3250 instrument. The sequence for Green Fluorescence Protein (GFP) was added to the end of all prints to increase sequence complexity and length to meet the oligosynthesizer printer requirements. The CasCore sequence is comprised of the Cas12 or 13 scaffold + the target specific assay sequence + the Luminex MTAG tag sequence (Figure 2). Target specific assay sequences = PhiX crRNA: 5’-GUGCUAUUGCUGGCGGUAUUGCU-3’; *C. pneumoniae (*Cp) crRNA: 5’-UGGCGCGAUGAUUCUCGAUU-3’; Orthopoxvirus (Opox) crRNA: 5’-CAGACAAACGAAGAAAGAACAGAC-3’.

**Figure 2.**
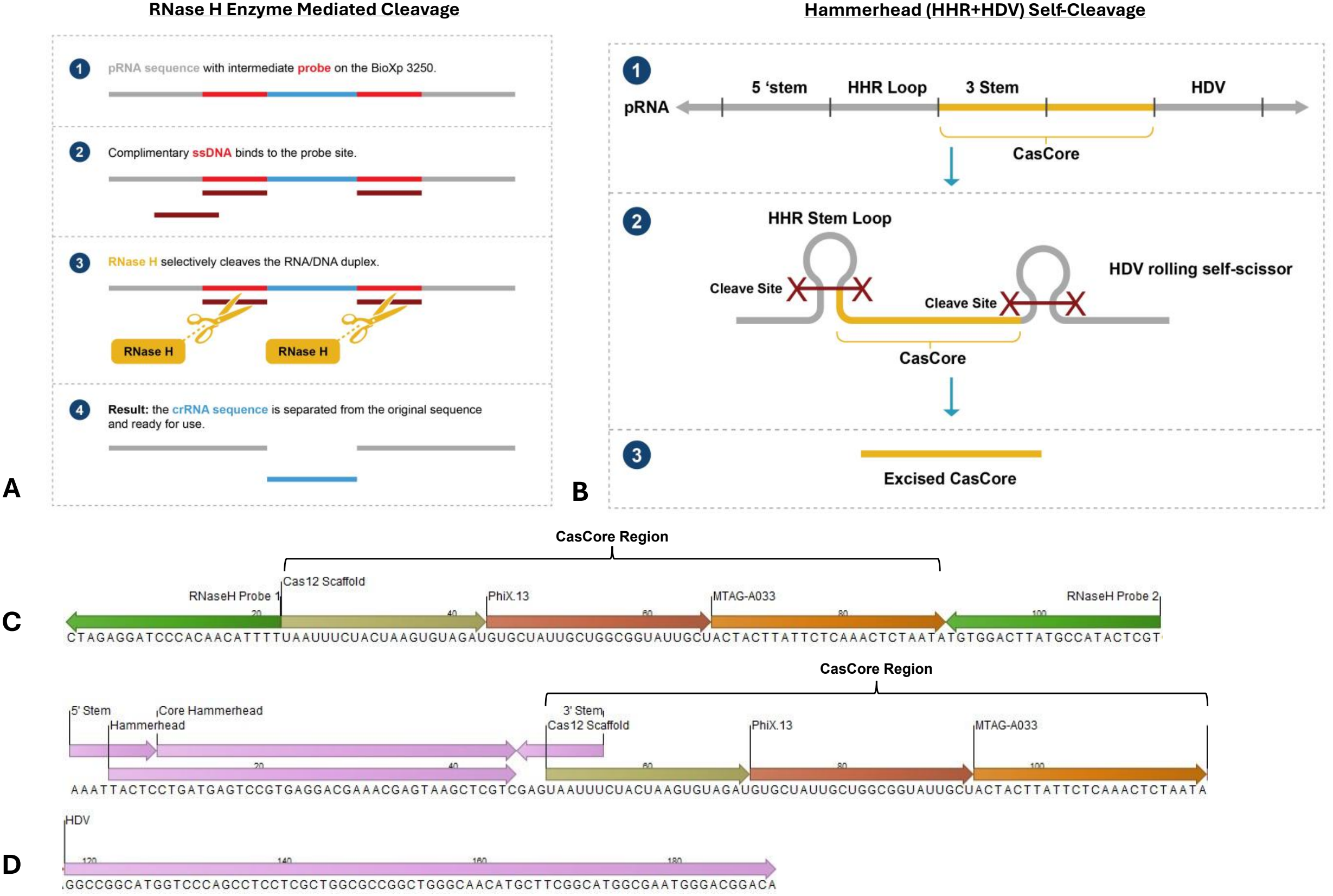
Synthesized crRNA Design. (A) RNase H enzyme mediated cleavage mechanism. (B) Hammerhead (HHR + HDR) self cleavage mechanisms. Example in silico construction of a PhiX crRNA assay oligosynthesizer print design with (C) RNase H and (D) Hammerhead ribozyme sequence cleavage motifs.

RNase H enzyme mediated cleavage design: The print design for RNase H enzyme mediated cleavage prints = Cap – Probe 1 – [CasCore] – Probe 2 – GFP (Figure 2A). RNase H cleavage crRNAs were designed with flanking probe sequences, RNase H Probe 1: 5’-CTAGAGGATCCCACAACATTTT-3’ and RNase H Probe 2: 5’-TGTGGACTTATGCCATACTCGT-3’.

Hammerhead self-cleavage design: The print design for hammerhead ribozyme cleavage prints = Cap – HHR – [CasCore] – HDV – GFP (Figure 2B). HHR and HDV refer to the hammerhead ribozyme and hepatitis delta virus self-cleavage motifs, respectively [13]. The provided HHR sequence is the loop portion of the stem-loop structure only, the complementary 6 nt 5’ and 3’ stem sequences were designed per pRNA to overlap with the 5’ end of the assay specific crRNA as to limit extraneous bases immediately prior to the CasCore region. HHR: 5’-CTGATGAGTCCGTGAGGACGAAACGAGTAAGCTCGTC-’3; HDR: 5’-GGCCGGCATGGTCCCAGCCTCCTCGCTGGCGCCGGCTGGGCAACATGCTTCGGCATGGCGAATGGGACGGACA-3’.

Designs were printed via the De novo mRNA synthesis kit with Clean Cap kit on a Telesis Bio BioXp 3250 (Telesis Bio, San Diego, CA USA). As all prints provide the DNA template and final RNA product, the DNA template material was used for the DNA positive control. pRNA products and post-RNase H cleavage products were quantitated and quality checked using the Bioanalyzer Small RNA Kit or RNA 6000 Pico Kits (Agilent Savage, MD USA).

### 2.2. RNase H Digest

The RNase H enzyme mediated approach requires a pattern of flanking anti-probe sequences to facilitate the excision of the intended CasCore region. Complementary DNA probes, 22 nt in length, anneal to the flanking regions around the CasCore region, creating RNA: DNA heterogeneous duplexes. The RNase H enzyme selectively cleaves these duplex sites, excising the interior CasCore from the original pRNA printed sequence.

Equal volumes of equimolar crRNA and DNA probes 1 and 2 were incubated at 95°C for 2 min, then cooled to 25°C over 45 min to allow DNA probes to anneal and create RNA:DNA duplexes (Sigma-Aldrich, St. Louis, MO USA). Next, 2 µg of RNA:DNA duplex, RNase H Reaction Buffer, RNase H, and NF H2O were combined to a 100 µL total volume reaction, incubated at 37°C for 20 minutes, and then the reaction was stopped with 0.5 M EDTA (New England Biolabs, Ipswitch, MA USA). crRNA constructs were evaluated using the Bioanalyzer Small RNA kit (Agilent, Savage, MD USA).

The RNase H enzyme manufacturer (New England Biolabs, Ipswitch, MA USA) recommends digesting oligonucleotide RNA: DNA duplexes at 50 µM, however the BioXp synthesizes RNA products at a much lower concentration. Therefore, three adapted RNase H cleavage reaction chemistries were evaluated to optimize based on the available construct concentrations: (1) as recommended by NEB, (2) increased duplex concentration, and (3) increased duplex concentration plus a 2× RNase H enzyme concentration.

### 2.3. Enzymatically inactive Cas proteins

Catalytically inactive *Lachnospiraceae* bacterium Cas12a (dLbCas12a; D908A and E925A substitutions) and *Ruminococcus flavefaciens* Cas13d (dCas13d; R239A and H244A substitutions) proteins were custom produced by GenScript. Recombinant proteins were expressed in Escherichia coli BL21(DE3) cells and purified by nickel affinity chromatography. dLbCas12a was further purified by SUMO protease cleavage followed by a second nickel affinity chromatography step and Superdex 200 size-exclusion chromatography. Protein purity was confirmed by SDS-PAGE and exceeded 85% for dLbCas12a and 90% for dCas13d.

### 2.4. ICECAP-Q: Hybridization & Quantitation

Commercially created crRNAs were purchased from Integrated DNA Technologies (IDT, Coralville, IA). crRNAs were complexed with 300 nM dCas12/13 enzyme, as appropriate, in Enzyme Buffer (40 mM Tris-HCl, 6 mM MgCl2) with RNase inhibitor (New England Biolabs, Ipswitch, MA USA). 33 µL of 1×10^3^ the corresponding MTAG beads (Luminex, Austin, TX USA) per designed crRNA were added per sample well with 20 µL of the crRNA/ dCas complex and incubated, shaking at 37°C for 60 minutes to allow the crRNA/Case complex to hybridize to the bead. Hybridized beads washed with Enzyme Buffer, blocked for 60 minutes shaking at room temperature with SuperBlock™ Blocking Buffer (ThermoFisher, Waltham, MA USA), and washed again with Enzyme Buffer. Targets were added per sample well. Nuclease-free water was added to the no template control (NTC) samples, genomic material was added to off target (OT) samples and incubated for 60 minutes at 37°C shaking. Following target co-incubation, beads were washed again with Enzyme Buffer to remove unbound target material. Qubit RNA IQ dye solution (ThermoFisher, Waltham, MA USA) was then added to all sample wells and read on a QuantStudio 5 on the x1-m1 channel for DNA targets or x5-m6 channel for RNA targets for 60 seconds (Figure 1B).

In the Proof-of-Concept experiment, crRNAs were then challenged with PhiX (#SD0031, Life Technologies), Modified Vaccinia Ankara (MVA, #NR-727, BEI Resources, Manassas, VA USA), or *Bordetella holmseii* (#H785, BEI Resources, Manassas, VA USA). Proof-of-concept screens were performed in technical triplicate.

### 2.5. Sequences of Concern Screening

Potential Sequences of concern (SOC) within any created target sequences were analyzed against a nucleotide BLAST database containing all select agent sequences specified by the USDA/CDC in accordance with the October 2024 White House SOC Policy (Supplementary Data 3) [14]. Screened sequences are analyzed as subsequences down their length with a “sliding window” 50 nucleotides long with a stride of one. Each subsequence is compared against a select agent database created from records retrieved from NCBI and the Refseq blast database (retrieved August 21, 2024) using a BLASTn call. The candidate sequences pass the check if for every subsequence, the subsequence best maps to a record in the Refseq database as opposed to a record in the Select Agent database. Quality of mapping is determined by the number of nucleotide mismatches, which is reported to the user at the end of the analysis alongside the top hit records in both databases. Biosafety and security concerns addressed in Patel, et al. 2025 [15].

### 2.6. Off-target Assessment

The following genomic material was used for ICECAP-Q assay specificity testing: *Bacillus thuringiensis* 97-27 (Bt, #NR-12315, BEI Resources), *Staphylococcus aureus* Witchita (#29213, ATCC, Manassas, VA USA), *Listeria monocytogenes* 10403s (#NR-13223, BEI Resources), Human Metapneumovirus (hMPV, #TN/83-1211, BEI Resources), Respiratory Syncytial Virus-A (RSV, #VR-1540, ATCC), and Human Parainfluenza Virus Greer-2 (HPIV, #VR-92, ATCC). Bt and hMPV pRNAs printed as both RNase H and hammerhead designs. Bt crRNA: 5’-UUAAAUGUUUUUUGAUCAAC-3’ / MTAG-A046; hMPV crRNA: 5’-UAACAUGGAAAGAUGUGAUG-3’ / MTAG-A072.

### 2.7. Ion-Exchange Chromatographic Characterization of crRNA and RNP Complex Formation

Samples analyzed via ion-exchange chromatography and mass spectrometry to provide evidence consistent with charge heterogeneity and RNP complex formation [16]. The method utilized an ACQUITY™ Premier liquid chromatography system, with a binary pump and a flow through needle (FTN) (Waters Corporation, Milford, MA USA). Analytical columns consisted of BioResolve SCX mAb, 3 µm 4.6 × 50 mm Column and Protein-Pak Hi Res Q, 5 µm 4.6 × 100 mm

Column were coupled together with a column union (Waters Corporation, Milford, MA USA). The column temperature was maintained at ambient conditions, with the sample temperature set to 8°C. Optical detection was achieved at 260 and 280 nm with ACQUITY™ Premier TUV Detector with a 5 mm titanium flow cell (Waters Corporation, Milford, MA USA).

Mobile phases “A” and “B” were prepared from 18.2 MΩcm water (Labconco, Kansas City, MO USA) using BIS-TRIS propane (10 mM, Sigma-Aldrich, St. Louis, MO USA), and sodium chloride (150 mM for MPA and 1M MPB, Sigma-Aldrich, St. Louis, MO USA). The pH of the mobile phases was adjusted to 6.5 ± 0.1 with hydrochloric acid / sodium hydroxide (Fisher Chemical) and filtered through 0.2 µm nylon membrane filters (Sigma-Aldrich, St. Louis, MO USA). Using a flow rate of 0.24 mL/min, an ionic strength gradient from ∼ 235 mM NaCl to 1,000 mM NaCl was conducted over a period of 52 minutes, followed by an 8 minute period of column equilibration to initial conditions.

Sample solutions for injections (10 µL injection volume used for all samples) were prepared in QuanRecovery vials (Waters Corporation, Milford, MA USA). Single component solutions of Cas 12 or 13 protein or gRNA were prepared by diluting 2.8 µL of analyte in 23.6 µL of a 50/50 blend of MPA/MPB. Solutions containing 2.8 µL of Cas protein and 3.5 µL of gRNA were combined in with 23.6 µL of a 50/50 blend of MPA/MPB to generate RNP complexes incubating for 60 min at 37°C prior to analyses. Ion-exchange chromatography was performed as a single analytical characterization experiment for each preparation. Because these analyses required relatively large amounts of material, replicate chromatographic measurements were not performed. The resulting chromatograms were used qualitatively to assess crRNA processing and RNP complex formation.

## 3. Results

### 3.1. crRNA Design and Synthesis

Two strategies were explored to excise the crRNAs from the interior region of the printed oligonucleotides, RNase H cleavage enzyme and hammerhead ribozyme, with the hammerhead method having the advantage of not requiring additional post-processing steps and therefore decreasing the overall workflow timeline.

As of 2024, the Telesis Bio BioXp 3250 benchtop oligosyntheiszer’s unique ability to print long single-stranded RNA sequences stems from its process of initial double-stranded DNA template creation, which is then used to synthesize the final single-stranded pRNA product with a variable poly-A tail. To verify each stage of this process, the initial full pRNA products, probe-annealed designs, and cleaved crRNAs were independently evaluated for expected construct size using an Agilent Bioanalyzer (Figure 3B).

**Figure 3.**
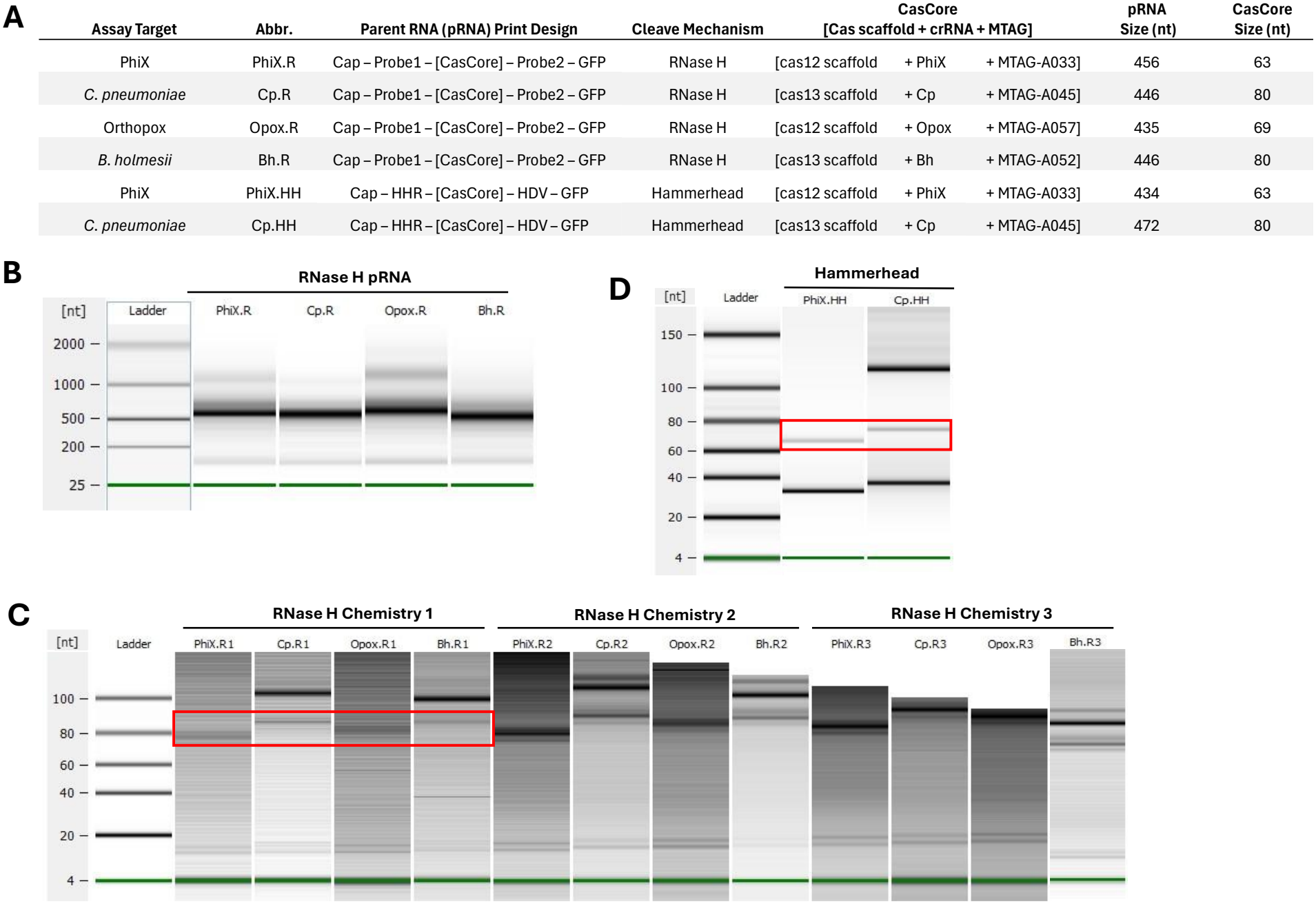
Synthesized crRNA Construction and Cleavage. (A) Printed crRNA designs for PhiX, *Chlamydia pneumoniae*, Orthopoxvirus, and *Bordetella holmesii* targets. (B) Bioanalyzer RNA 6000 Pico analysis of printed RNase H design pRNA. Total print length as shown by gel includes the addition of a variable length 80-100 nt poly-A tail. (C) Bioanalyzer Small RNA analysis of digested crRNAs across the three RNase H optimization chemistries; crRNA nomenclature addition of .1-.3 to indicate Chemistries 1-3, respectively. Step down gel columns due to manual reference marker setting. (D) Bioanalyzer Small RNA analysis of hammerhead design pRNA. The green line highlighted bands indicate the lower reference marker (at 25 nt for the RNA 6000 Pico kit; at 4 nt for the Small RNA kit) for Bioanalyzer gel sample alignment. Red boxes in (C) and (D) indicate presumed excised CasCore regions of interest, band sizes correspond to the CasCore sizes in Fig. 3A.

The BioXp 3250 transcription process, which converts the DNA template to the ssRNA product, adds an additional variable length poly-A tail to the end of the pRNA sequences and results in an approximate 80-100 nucleotide increase to the original *in silico* design. In Figure 3B, the undigested pRNA’s demonstrate strong banding within this expected size range. The dual RNase H probe designs then underwent the three RNase H optimization chemistries as described in Section 2.2 (Figure 3C). All three RNase H cleaved construct chemistries appeared to be successful as indicated by distinct banding at the approximate expected sizes per approach type. From this gel analysis, the RNase H Chemistry 1 (the NEB-recommended chemistry) was selected for future use based on the presence of distinct banding at the expected CasCore size region and the visually lowest amount of background. Although stronger banding in the size range of interest was observed in the RNase H Optimization Chemistries 2 and 3, there was concern of increased enzyme and/or probes interfering with the follow-on ICECAP-Q chemistry. Since no sample clean-up is performed post-RNase H digest, extraneous material across all optimization chemistries is to be expected and can be seen as the shadowed background in the Figure 3C Bioanalyzer gel.

In Figure 3D, the hammerhead pRNA’s demonstrate clear and concise banding roughly aligning to the expected fragment sizes of the 63-80 nt CasCore regions of interest. Together, this gel analysis supports the CasCore regions of interest have successfully been excised from the printed parent RNA using both the RNase H and hammerhead strategies.

### 3.2. Ion Exchange Chromatography

To provide orthogonal evidence supporting the successful complexation of crRNAs with Cas enzyme, the synthesized and excised products were analyzed by an ion-exchange chromatography method with UV detection at both 260 and 280 nm wavelengths. The method features combined strong cation exchange (SCX) and strong anion exchange (SAX) chromatography columns to retain both RNA and proteins in a single method [22]. The shorter SCX column retains the positively charged Cas proteins of interest, which elute first as the ionic strength of the gradient increases. The longer SAX column, conversely, retains the negatively charged crRNA targets which elute later in the method near the end of the ionic strength gradient. The hybridized nature of the RNP complexes typically results in a more neutral net charge on the surface than either single component; thus, these complexes tend to elute earlier. If the stoichiometric ratios of Cas protein and crRNA are perfectly matched, the result should be a complete consumption of the precursor components to form a single RNP peak and no remaining Cas or crRNA, as can be seen in Figure 4B with the near full consumption of the crRNA. Peaks indicating remaining Cas and crRNA in the complexed samples are likely due to slight mismatch in the ratios of the added precursors, or the complexation not going to full completion.

**Figure 4.**
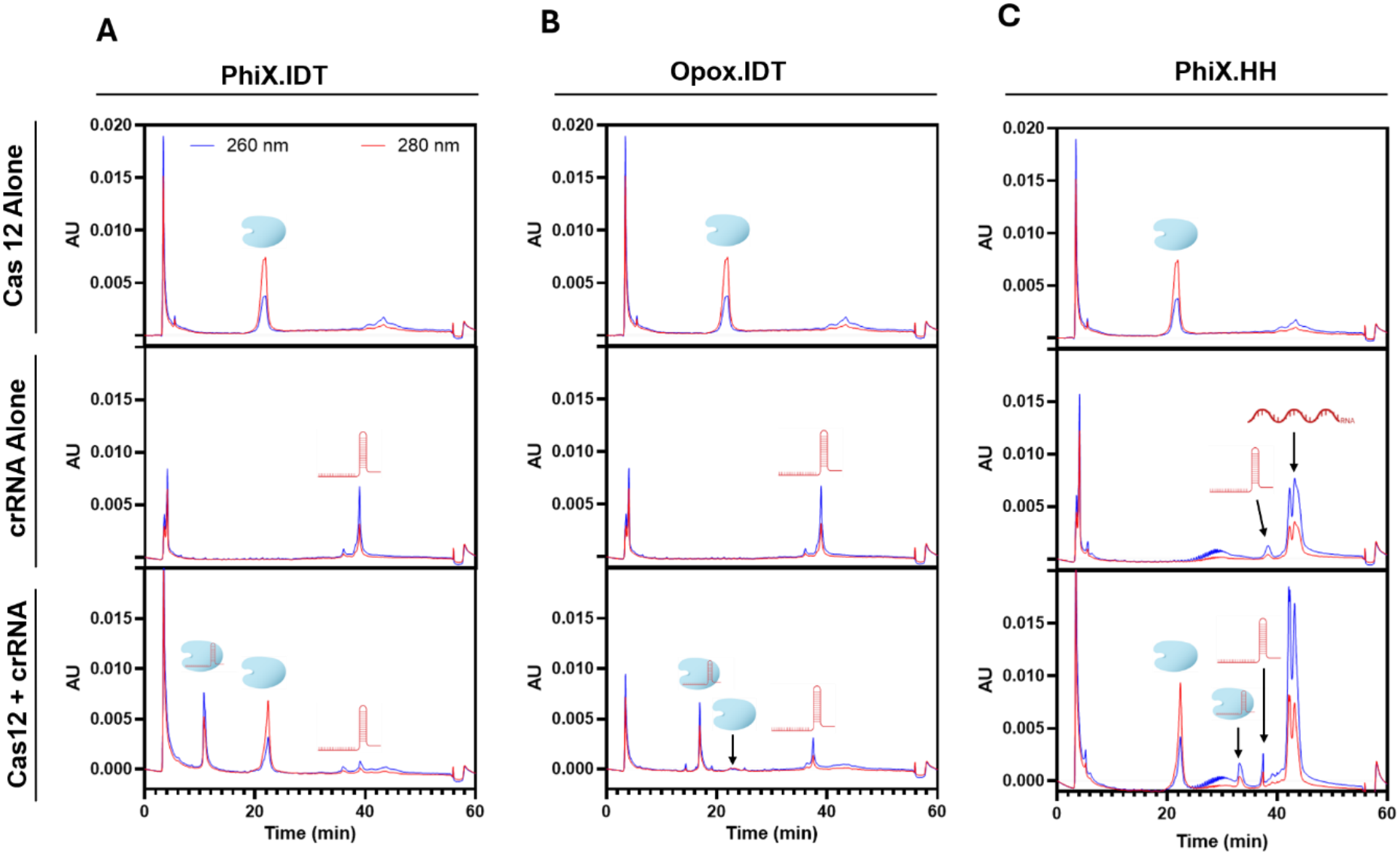
Ion Exchange Chromatography of crRNA formation. (A) commercially obtained PhiX (PhiX.IDT) crRNA and Cas12 (B) commercially obtained Opox (Opox.IDT) crRNA and Cas12 (C) printed hammerhead PhiX (PhiX.HH) crRNA and Cas12; each shown with Cas12 alone, the crRNA alone, and the Cas12 and crRNA complexed together. Large initial peak in all chromatograms = solvent front. Ion-exchange chromatographic analyses were performed once for each preparation and are presented as qualitative characterization data.

To demonstrate this, commercially purchased Cas12/13 proteins and corresponding crRNAs were analyzed. Figures 4A and 4B demonstrate typical chromatographic behavior of commercially obtained crRNAs with the same CasCore designs as defined in Figure 3A. Here, the single components samples exhibit a peak corresponding to either the Cas protein or crRNA, and the complexed samples exhibits the formation of a new, earlier eluting peak and reduction in the peak areas corresponding to the Cas or RNA components proportional to the efficiency of the complex formation. Notably, the crRNA region of the chromatograms exhibits more than a single peak for both the commercial crRNA and the crRNA produced via the processes described in this manuscript. This is commonly seen in IEX chromatography as the native conditions of the mobile phases (as opposed to the denaturing conditions used in reversed-phase liquid chromatography) retain the charge heterogeneity brought about crRNA by its secondary structures. This can provide additional information into the properties of the precursor materials not seen via other techniques.

The chromatography for a representative crRNA produced in this work are shown in Figure 4C. Since the commercial materials have undergone some degree of purification, the chromatographic baseline is cleaner compared with the in-process crRNA. For example, there are more peaks observed in the chromatogram for both the crRNA single component and hybridized samples. Despite this, the appearance of a new peak is noted in the complexed sample at ∼ 33 minutes that is not observed in either of the single component injections for commercially purchased materials. This new peak is characteristic of an RNP complex formation between the commercially available Cas and the synthesized RNA target. The retention time was also notably shifted compared to the examples containing all commercially available analytes, and it is theorized that this is due to the lack of purification in the RNA target once it is cleaved. The additional remaining non-target components are likely interacting in solution resulting in the shift in chromatographic retention time. While further purification of the target crRNA samples may not be needed for the application demonstrated here, it does highlight the unique orthogonal information that can be obtained by IEX chromatography.

### 3.3. Proof of Concept Activity Assay

Excised crRNAs were then tested *in vitro* using the ICECAP bead-based Cas detection chemistry to evaluate target capture and detection. A bead-based chemistry was chosen as it allows for the complete removal of unbound molecular additions between each step by intermittently sequestering beads at the well base. This detection chemistry works by binding the Cas/ crRNA complex to a bead via complementary tag, leaving the complex available for pathogen target capture: (1) The crRNA with a tag sequence on one end is complexed with Cas enzyme, (2) the crRNA/Cas complexes hybridize to beads via the anti-tag sequence, (3) pathogen target is added and unbound target is washed away, and (4) bound target is detected using Qubit genomic dye (Figure 1B).

In this proof-of-concept experiment, two of the previously described Cas12 crRNAs were chosen for DNA target detection – PhiX and Orthopox. The PhiX crRNA is inclusive of the PhiX synthetic marker material and the Orthopox crRNA is inclusive of any Orthopox virus; both crRNA designs were designed to be exclusive of non-in group targets to include bacteria such as *Bordetella holmesii,* used here as a readily available off target material. Together, these two assay selections demonstrate detection ability across synthetic genomic material and real pathogens target types. For both assays, the hammerhead and RNase H cleavage optimization chemistries were tested alongside the identical commercially synthesized IDT crRNAs. PhiX and Orthopox detection crRNA screens were performed in triplicate and tested with PhiX (4.30×10^11^ copies) and a Modified Vaccinia Ankara (4.00×10^3^ PFU, extracted), respectively. The crRNas were also challenged with a no target control (nuclease-free deionized water) and an off target (*B. holmesii,* 3.50×10^9^ copies).

Both assays generated target-associated fluorescence signals that were generally greater than the corresponding negative-control and off-target samples. (Figure 5A, 5B). MVA was detectable at the tested concentration; however, no formal limit of detection, dynamic range, or analytical sensitivity assessment was performed. Therefore, comparisons with PCR sensitivity cannot be made from the current dataset.

**Figure 5.**
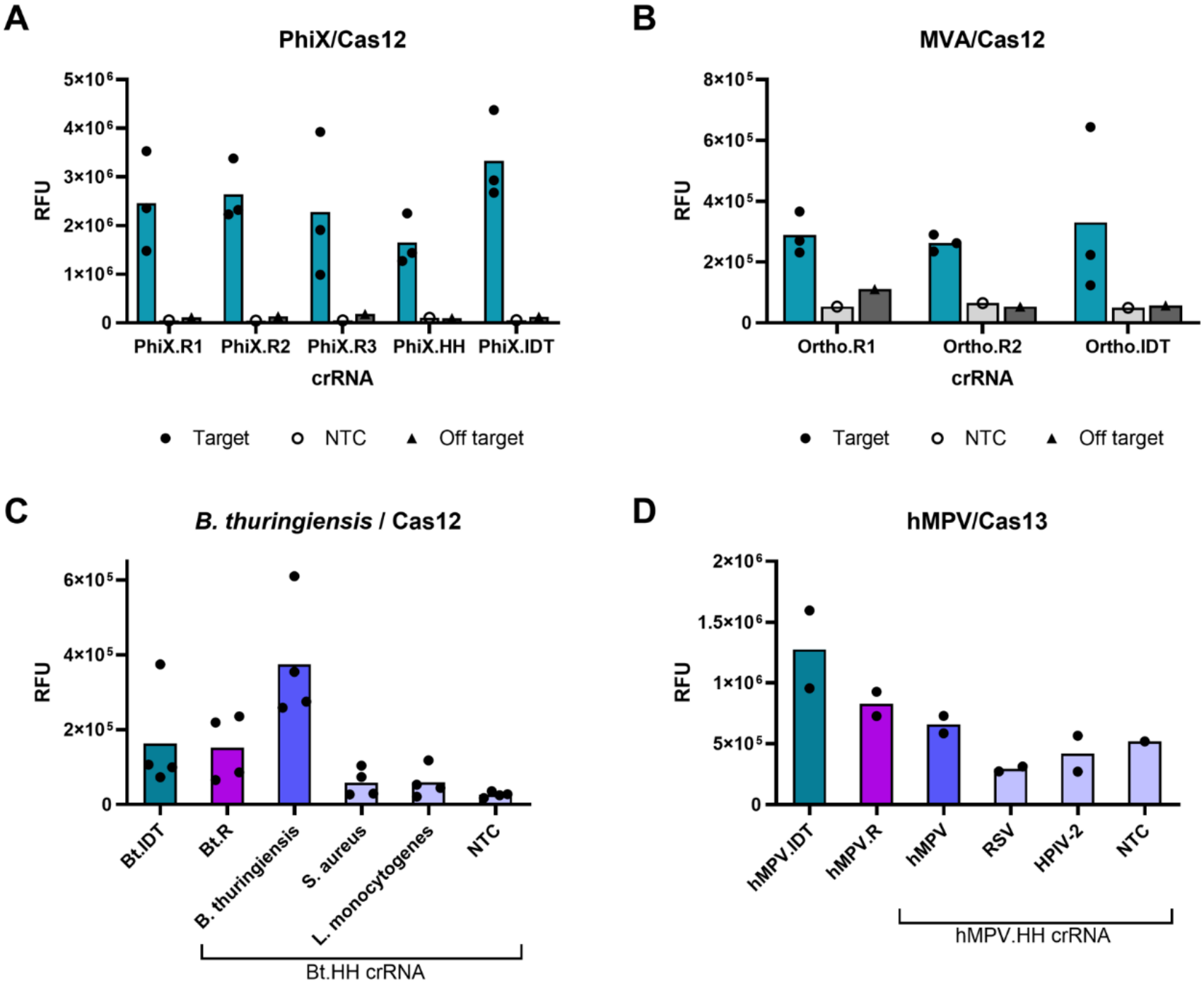
Printed crRNA Target Detection. (A-B) Proof of Concept. Bead Based crRNA-to-Detection Proof of Concept using oligosynthesizer printed crRNA designs for PhiX RNase H 2 probe design (PhiX.R), PhiX hammerhead design (PhiX.HH), and Orthopox RNase H (Ortho.R) printed designs. Qubit Dye Target Detection of (A) PhiX by PhiX crRNAs and (B) Modified Vaccinia Ankara by MVA crRNAs. .R1 = RNase H cleavage chemistry 1, .R2 = RNase H cleavage chemistry 2, .R3 = RNase H cleavage chemistry 3, .HH = Hammerhead, .IDT = IDT commercially obtained crRNA, NTC = No Target Control, Off Target = Bordetella holmseii. Fluorescence is expressed as a unitless delta between initial capture time points. Ortho.R3 and Ortho.HH were dropped from final data analysis due to experimental abnormalities. (C-D) crRNA Comparison with Off-target Specificity Assessment. (C) Bacillus thuringiensis / Cas12 and (D) Human metapneumovirus / Cas13. NTC = No Target Control. All off-target organisms challenged with the hammerhead ribozyme crRNA design for each assay. Bars represent mean fluorescence; points represent individual technical replicates.

### 3.4. Fluorescent channel filter validation

The Qubit RNA IQ dye was chosen as the reporting fluorescent dye as it contains two separate dyes for which the original intention was to differentiate between long RNA and short, degraded RNA. Here, the RNA IQ Dye has been repurposed to act as a multipurpose bound-DNA and -RNA reporter for the ICECAP-Q detection assay.

Supplement 1 illustrates the overlapping excitation and emission wavelengths between the QuantStudio instrument filters and RNA IQ dye components to identify potential available channels that can be used for bound DNA or RNA target detection. The raw fluorescent values via all available filters were then compared with a DNA and RNA target. While both the x1-m1 and x1-m2 channels could potentially detect the presence of DNA, the x1-m1 channel demonstrated the best true positive sample detection via differentiation between DNA versus dye alone for both the DNA PhiX target alone and DNA bound by the ICECAP-Q chemistry Cas-complex (Supplement 2A, 2B).

Additionally, the lack of fluorescence at the x5-m5 and x5-m6 channels shows that the presence of complexed crRNAs does not generate significant background fluorescence and thereby does not impact target reporting.

To evaluate the detection ability of RNA IQ for RNA targets, MS2 RNA evaluated alone was found to generate raw fluorescence (quantified as raw fluorescence units, RFU) at x1-m1/ x2-m2, as expected for intact long RNA, and some fluorescence at x5-m5/ x5-m6, indicating partial degradation of unbound MS2 under the original intention of the RNA IQ dye (Supplement 2C).

However, when used in conjunction with the ICECAP-Q chemistry, bound RNA target hMPV exhibited high fluorescent differentiation in comparison to NTCs (No Target Controls) in the x5-m6 channel but limited fluorescence in the x1-m1 channel (Supplement 2D).

Together, this data supports the off-label use of Qubit RNA IQ dye as a dual purpose bound-DNA/ RNA indicator, using channel x1-m1 for bound DNA and x5-m6 for bound RNA, in the ICECAP-Q detection chemistry.

### 3.5. Preliminary Off-Target Assessment

To further compare the ICECAP-Q detection efficiency of commercial versus printed crRNAs and evaluate off-target performance, CasCADE-designed crRNAs for a DNA target (*Bacillus thuringiensis*) and an RNA target (Human Metapneumovirus, hMPV) were commercially produced to compare against the sequences that were printed then RNase H excised or printed then hammerhead ribozyme excised. The hammerhead excised crRNAs were then also challenged with three appropriate off-targets (Figure 5C,5D).

Of the crRNA types, the *B. thuringiensis* hammerhead crRNA demonstrated the highest target binding and therefore detection efficiency of the three types. Further, the *B. thuringiensis* hammerhead crRNA was selective for the *B. thuringiensis* target while demonstrating limited detection of *S. aureus*, *L. monocytogenes*, and the negative control (Figure 5C). These results indicate that hammerhead ribozyme-mediated excision can produce functional crRNAs that retain both detectable target discrimination and strong target-associated signal for DNA detection, supporting the feasibility of on-demand crRNA production for DNA-target detection.

However, the hMPV IDT crRNA had greater detection of the target material in comparison to the printed crRNAs. This assay also had higher off-target and negative control fluorescence (Figure 5D). Interpretation of the hMPV results is limited because matched off-target controls were not evaluated for all crRNA preparation methods. Nevertheless, the hammerhead-derived hMPV assay demonstrated only modest separation between target and control samples, indicating that target discrimination was less pronounced than observed for the DNA-based assays. These findings further support the need for empirical guide evaluation and assay optimization, particularly for RNA targets.

### 3.6. On-demand Assay Creation Simulation

To simulate the response to a real-world emerging biothreat, we imagined two distinct potential scenarios. In the first scenario, there is a manufactured pathogen comprised of a completely discrete sequence outside of documented genomic records and is therefore a “complete unknown.” To simulate this, a randomized 300 bp DNA sequence (named Randomized DNA, RanDNA) was generated using a GenScript sequence generator and screened for human genome exclusivity (Figure 6A). In the second scenario, a new strain of a well-characterized pathogen emerges. To mimic this, we chose an interior 200 nt region of the West Nile Virus and mutated the sequence a genomically similar distance away from a wild type parent sequence (reference accession: NC_009942) as other variants (West Nile Virus “Strain X”, WNVX) (Figure 6B). To verify the safety of both the RanDNA and WNVX sequences, both were screened via a Sequences of Concern screening pipeline (see Methods Section 2.4) that analyzed each across all 6 potential reading frames for homology to known pathogenic sequences. Neither sequence bore resemblance to any known SOC and was therefore cleared for synthesis by institutional biosafety.

**Figure 6.**
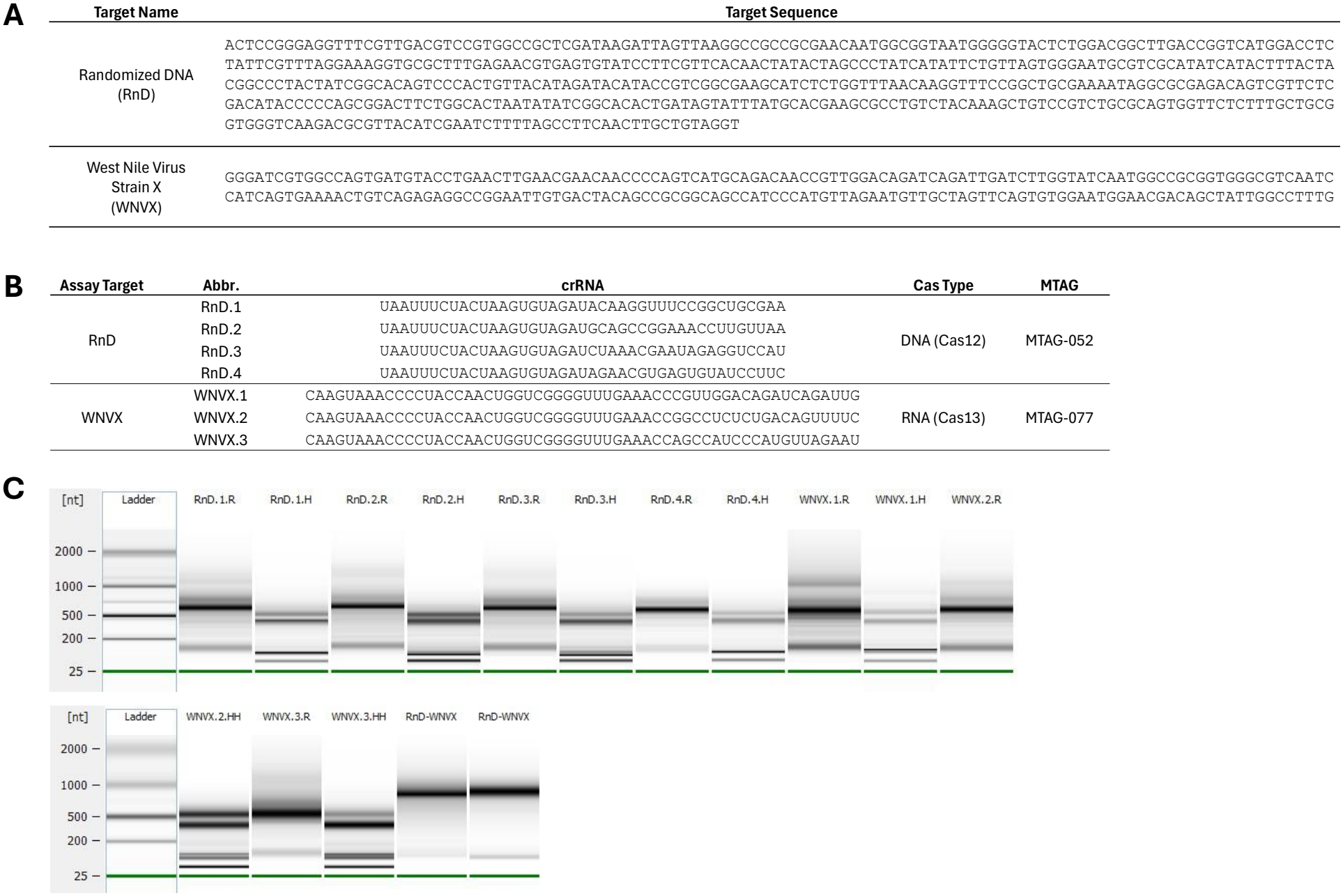
Rapid Assay Creation Simulation, crRNA design. (A) Faux pathogen target design of Randomized DNA (RanDNA) and West Nile Virus Strain X (WNVX) for the assay configurability scenario (B) Corresponding crRNA designs for oligosynthesis printing for the RanDNA and WVNX targets. Each crRNA design was printed as both a RNase H design (Cap – Probe1 – [CasCore] – Probe2 – GFP) and hammerhead ribozyme (Cap – HHR – [CasCore] – HDV – GFP) design. Guide Core = Cas12/13 scaffold + target specific crRNA + MTAG anti-sequence. Positive Controls printed as Cap – RnD – WNVX, total length 724 nt. (C) Bioanalyzer RNA 6000 Pico kit analysis of the pRNA from the BioXp 3250. Printed oligos follow the naming schema in (B) with the addition of .R (RNase H) or .HH (hammerhead ribozyme); RnD-WNVX = the positive control sequence for the Randomized DNA target and West Nile Virus “Strain X” target. The green line at the 25 nt band is the lower reference marker for Bioanalyzer gel sample alignment.

The Randomized DNA and West Nile Virus “Strain X” target sequences were then input into CasCADE to generate four crRNAs that met all design criteria. Each of these crRNAs were printed with RNase H flanking probe sites and hammerhead motifs. Positive Control material was also printed within the same BioXp run by ligating the RanDNA to the WNVX material and using the resultant DNA product for the RanDNA assay and RNA product for the WNVX assay. The crRNAs were challenged with a high-copy positive control (2.24 × 10¹⁰ copies) to confirm target detection, while off-target performance was evaluated using a lower concentration of an off-target control (*Bordetella holmseii*, 5 × 10⁶ copies) and a no-template control (Figure 7). Interpretation of these off-target assessments is limited by the fact that target and off-target materials were evaluated at different input concentrations. Therefore, the results should not be interpreted as a quantitative assessment of cross-reactivity, specificity, or discrimination performance.

**Figure 7.**
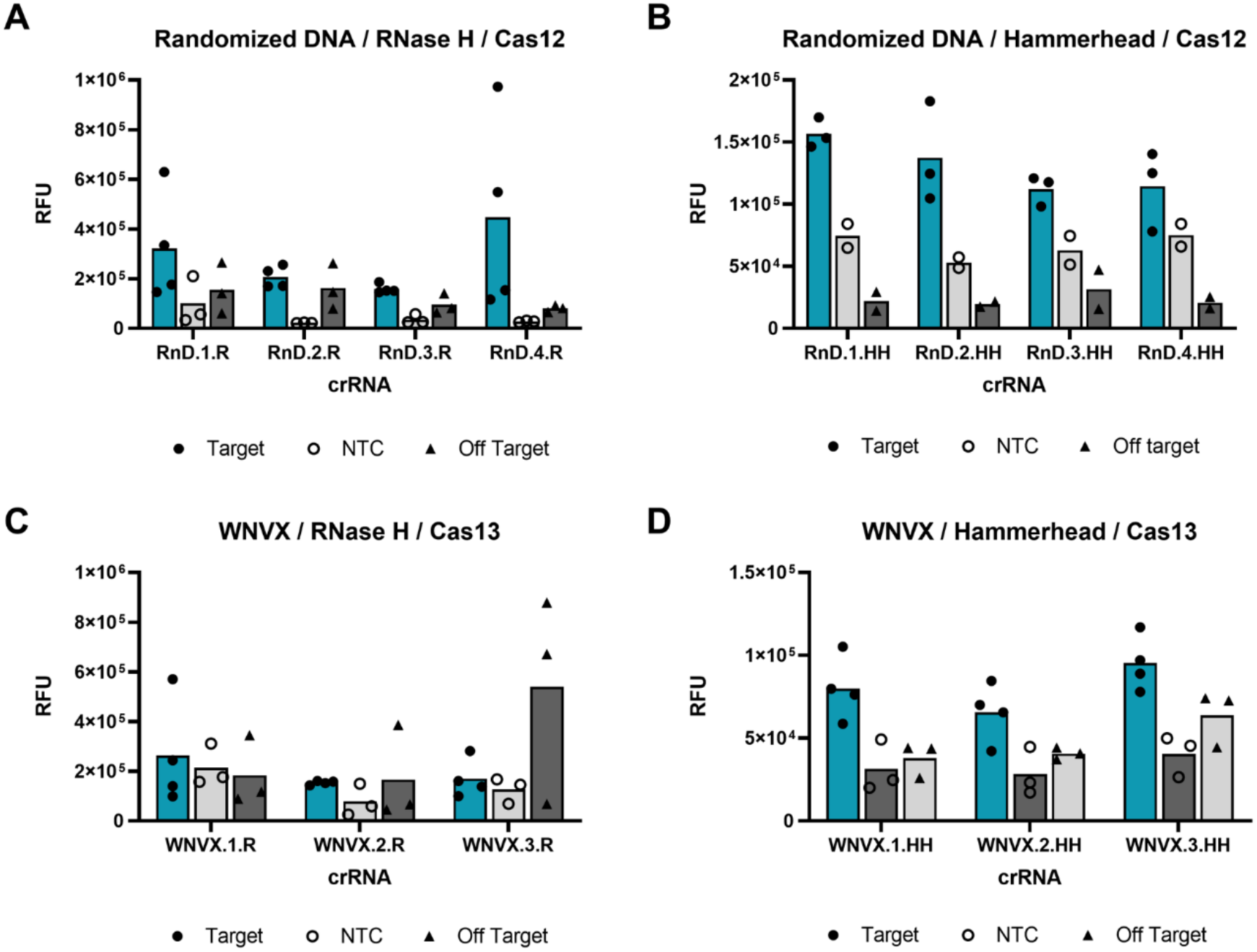
Rapid Assay Creation Simulation. (A) Randomized DNA Target / Cas12 detection, RNase H excised for assays RanDNA.1-.4 (B) Randomized DNA Target / Cas12 detection, hammerhead ribozyme excised for assays RanDNA.1-.4 (C) West Nile Virus “Strain X” Target / Cas13 detection, RNase H excised for assays WNVX.1-.3 (D) West Nile Virus “Strain X” Target / Cas13 detection, hammerhead excised for assays WNVX.2-.3. NTC = No Target Control, Off Target = *Bordetella holmseii*. Bars represent mean fluorescence; points represent individual technical replicates

Interestingly, each of the designed crRNAs performed differently despite all adhering to the requisite guide design criteria and/or the same design performing differently dependent on the cleavage method. In the hammerhead randomized DNA set, all guides successfully detected the target more than off target and negative control with the RanDNA.1 being the most successful.

However, for the comparable RNase H set, RanDNA.4 performed by far the best with strong differentiation between target and non-target samples (Figure 7A, 7B). These findings suggest that computational guide design criteria alone are insufficient to predict crRNA performance and that the RNA processing strategy can influence guide functionality. Differences in cleavage chemistry may affect the precise termini, structural conformation, or folding of the mature crRNA, ultimately altering Cas12-mediated target recognition and assay performance. Consequently, empirical validation remains an important component of crRNA optimization, even when guides satisfy established design parameters.

For the WNVX set, all three of the WNVX guides seemed to display consistent detection trends between the hammerhead and RNase H cleavage sets (Figure 7C, 7D). Between them, WNVX.1 hammerhead had the best detection ability while WNVX.3 demonstrated high detection of the *B. holmesii* off target material. Notably, WNVX.3 exhibited off-target fluorescence equal to or greater than target-associated fluorescence, indicating that not all computationally selected guides provided effective target discrimination under the conditions tested. Across the DNA (Cas12) and RNA (Cas13) systems, hammerhead cleavage appeared advantageous under the conditions evaluated due to no additional post-print processing time and overall better target detection. While there is still room for optimization, this simulation demonstrates that a candidate molecular detection assay can be generated and preliminarily evaluated within a short period of time.

The sequence-to-detection simulation with Randomized DNA and West Nile Virus Strain X targets was also performed to estimate workflow timing and identify practical bottlenecks of each step of this process. However, due to unforeseen circumstances, this test scenario was delayed at multiple points. However, while the exact outcome differed from expectations, the estimated times derived from prior iterations of the experimental scenario can still be used in conjunction with this simulation to provide reliable reference points. These estimates were based on consistent patterns and trends observed across multiple runs, providing a general framework for understanding the typical duration of tasks or events.

The overall sequence of the proposed on-demand assay development workflow can be broken into three stages: CasCADE crRNA design, oligosynthesis, and ICECAP-Q assay validation. If one considers the receipt of target sequences at “T_0_”, it takes an operator approximately five minutes for sequence and requirement entry into the CasCADE design pipeline and then two hours for the pipeline to run and output ranked crRNA designs. These designs are then handed off for incorporation into the synthesis kit design and ordered. The longest step in this process is the kit creation and shipment from the vendor, which typically takes five days from order to receipt. However, with the advent of newer technologies already entering the market, this step will likely be reduced down to synthesis design for immediate in lab printing. Once received, the oligosynthesis kit is run overnight with little to no delay to the overall timeline. Assuming the use of a hammerhead crRNA design, which does not require post-print processing, the created crRNAs can then be complexed to Cas enzyme and complexed to beads (one hour), tested via the ICECAP-Q detection chemistry (five hours), and immediately read for fluorescent detection (1 minute). In all, even as unexpected variables arose during the timed scenario, these anomalies do not completely negate the reliability of the estimated times, as they were based on historical data. The broader trends from other runs still offered a valid benchmark for a total best-case estimated assay development time of seven days.

## 4. Discussion

In initial proof of concept experiments, parent RNAs were successfully printed and the interior CasCore regions excised using the hammerhead ribozyme and RNase H enzyme approaches. Printed crRNAs also proved to appropriately complex with the Cas enzyme when analyzed using ion chromatography and compared to commercially sourced crRNAs.

Both CasCore excision methods successfully resulted in useable crRNAs, and the hammerhead ribozyme design was selected for the CRISPR-crRNA Sequence-to-Detection workflow as this design required no post-print processing. Differences in the target detection between hammerhead and RNase H excised crRNAs is likely due to two reasons (1) lesser handling of the printed RNA guide to include freeze/ thaw cycles, heat incubation, and the introduction of EDTA during the RNase H enzyme cleavage protocol and (2) the increased amount of non-guide genomic material in the post-RNase H cleavage mix to include unbound ssDNA probes. Results generally demonstrated detectable target-associated signals relative to control samples, although some guides exhibited limited target discrimination.

Unlike conventional Cas12/Cas13 trans-cleavage assays, which achieve kinetic signal amplification because each activated nuclease can cleave many reporter molecules, our assay relies on mass-action capture, where each target-binding event contributes a finite amount of signal. Consequently, the theoretical sensitivity is governed by target capture efficiency and background fluorescence rather than catalytic turnover. Here, the principal limitation on the limit of detection (LOD) was residual dye background from MTAG beads, which reduced the achievable signal-to-noise ratio at low target concentrations. We mitigated this effect through bead washing and assay optimization to minimize nonspecific fluorescence while preserving capture efficiency, although further reductions in bead autofluorescence or dye leaching should enable lower LODs in future iterations.

While the ICECAP-Q detection chemistry successfully differentiated target samples from negative-control and off-target samples, the Cas12-based DNA assays generally produced larger fluorescence differences between target and control samples than the Cas13-based RNA assays.

Similar trends have been observed in previous iterations of the ICECAP platform, suggesting that the effect is not solely attributable to the crRNA production method used in this study [17]. Because mechanistic controls were not included, the relative contributions of guide performance, target stability, capture efficiency, nucleic acid integrity, and dye response cannot be distinguished. Several factors may contribute to the observed differences between the DNA and RNA assays, including reduced stability of RNA targets during handling and storage, degradation of RNA sequences at the crRNA binding site, differences in target accessibility, variation in crRNA folding, and assay-specific capture or detection efficiencies. Consequently, the present data support only the observation that Cas12-associated assays generated stronger target-associated signals under the conditions tested. Additional studies incorporating mechanistic controls will be required to determine the factors underlying these differences. Further optimization of RNA target preservation, crRNA design, and assay conditions may improve the performance of Cas13-based detection within the ICECAP-Q framework. In addition, target and off-target materials were evaluated at different concentrations in the assay configurability experiments. Accordingly, these results should be interpreted only as preliminary off-target assessments and not as quantitative measurements of assay specificity or cross-reactivity.

Importantly, the assay development workflow described here is independent of the final detection chemistry. Future work will integrate this reconfigurable crRNA generation process with newer ICECAP detection formats currently under development, enabling rapid assay creation while leveraging improved analytical performance and automation capabilities. To note, unbound MTAG beads readily bind the Qubit RNA IQ dye due to the unbound MTAG sequences, which can create potentially confounding high fluorescence in samples that should have low or no target detection.

We also acknowledge that the Telesis Bio BioXp 3250 requires an external manufacturing component. The customer does the initial sequence design, which is sent to Telesis Bio to create a custom kit with the oligonucleotide precursors, enzymes, and reagents needed to build the designs. This custom kit is then sent to the customer to be put into the instrument for final assembly. At the time of this work, the BioXp 3250 was the only instrument capable of synthesizing ssRNA ≥ 100 nt from digital sequence. However, there are other desktop oligosynthesizers that are fully self-contained from *in silico* design-to-print, and options for same-day, on-premises gene synthesis are expanding with workflows such as the Gibson SOLA platform from Telesis Bio.

Because approximately five of the seven projected workflow days are currently attributable to vendor kit preparation and shipment, the laboratory-based components of the workflow can be completed in approximately two days once synthesis materials are available. Consequently, future advances in on-demand nucleic acid synthesis platforms or reductions in kit provisioning time could substantially shorten the overall design-to-validation timeline relative to the approximately weeklong workflow described here.

In the simulation exercise, the CasCADE-designed and printed crRNAs did not perform equivalently despite all crRNA sequences satisfying the same computational design criteria. This finding highlights that, while candidate crRNAs can be identified, they do not reliably predict relative performance, and that identification of design factors associated with performance is still an open problem. Consequently, empirical testing remains an essential step in assay development, as it does for established molecular diagnostics such as PCR for the continued refinement of crRNA design protocols. By substantially reducing the time required to synthesize and evaluate multiple candidate crRNAs, the ICECAP-Q workflow enables rapid experimental screening and optimization, accelerating assay development while accommodating the inherent uncertainty in guide performance prediction.

Beyond biothreat detection applications, to our knowledge, this study is among the first demonstrations to: (1) excise interior crRNA sequences from desktop-synthesized RNA constructs; (2) evaluate the resulting guides through orthogonal analytical and functional assays; and (3) demonstrate the feasibility of leveraging oligosynthesizers to create a more robust assay development turn around. As CRISPR/ crRNA-based detection chemistries become more common, established methods such as these will hopefully provide a foundation for future work. This effort represents a method proof-of-concept where the full sensitivity of the ICECAP-Q chemistry has not yet been determined.

## 5. Conclusion

In this proof-of-concept study, we have demonstrated the feasibility of the integration of computational design, benchtop RNA synthesis, and experimental assay validation into a unified rapid reconfiguration workflow. Under the conditions tested, Cas12- mediated DNA target detection generally produced larger fluorescence differences between target and control samples than Cas13-mediated RNA target detection using the ICECAP-Q chemistry. While the hammerhead crRNA CasCore excision did not consistently prove to have greater target binding over the RNase H method, the hammerhead design strategy is the recommended workflow choice to support speed and ease of implementation.

While an uninterrupted sequence-to-detection process from start to finish (as defined in Figure 1) has not yet been demonstrated, the total timeline of the individual protocols is estimated to be one week. These initial findings suggest that computational guide design criteria alone are insufficient to predict crRNA performance and that the RNA processing strategy can influence guide functionality. Differences in cleavage chemistry may affect the precise termini, structural conformation, or folding of the mature crRNA, thereby influencing target binding and overall assay performance. Consequently, empirical validation remains an important component of crRNA optimization, even when guides satisfy established design parameters.

A key strength of this synthesizer-based method is being able to print positive control genomic material based on a provided target sequence. In the early days of any outbreak, laboratory handling requirements are uncertain at best and often default to high biocontainment requirements. While this default mindset keeps scientists safe during initial characterization, it undeniably limits the volume and speed of work.

By leveraging the CasCADE design pipeline, a commercially available desktop oligosynthesizer, and the ICECAP-Q detection chemistry, this proof-of-concept workflow demonstrates the feasibility of rapidly generating and evaluating candidate crRNAs for *in vitro* detection of pathogens and other genomic targets.

## Acknowledgements

Support from the DARPA Biological Technologies Office as part of the Detect It with Gene Editing Technologies (DIGET) program funded under the Naval Information Warfare Center contract N66001-21-1-4048 which is awarded to MRIGlobal. Approved for Public Release, Distribution Unlimited. The authors thank Craig Willis, Pamela Winegar, Landon Adebiyi, and Sarah Pope for programmatic support and Garrett Dalton for graphic support.

## Disclaimer

The views, opinions and/or findings expressed are those of the authors and should not be interpreted as representing the official views or policies of the Department of Defense or the U.S. Government.

## Author Contributions

J.L.L. and R.W. conceived the study and secured funding. Methodology was developed by E.J., C.S., P.D., J.H., R.G., K.S., R.W., and J.L.L. Experimental investigation was performed by E.J. and K.S. Software was developed by C.P., P.D., and J.R. Validation was performed by E.J. Data visualization was conducted by E.J., R.G., and J.L.L. The original manuscript draft was prepared by E.J., C.P., and R.G. Manuscript review and editing were performed by C.S., J.H., R.G., R.W., and J.L.L. J.L.L. coordinated project administration. R.W. and J.L.L. supervised the study. All authors reviewed and approved the final manuscript

## Data Availability

Raw fluorescence measurements, representative chromatographic outputs, and supporting analysis files are available from the corresponding author upon reasonable request.

