## Supplemental Figures S1-S2 for "A Programmable Proof-of-Concept Workflow for On-Demand CRISPR–crRNA Sequence-to-Detection Assays"

*Corresponding author: jllucas@gmail.com


### Contents


Supplementary Figure 1. QuantStudio Channel and RNA IQ Dye Overlap

Supplementary Figure 2. Raw Fluorescent Channel Comparison

| QuantStudio 5 Available Channels | | | | RNA IQ Dye Components | Possible Detection Target |
|---|---|---|---|---|---|
| | | Filter Wavelength (nm) | | | |
| Peak filter | Color | Excitation | Emission | | |
| x1-m1 | Blue | 470 ±15 | 520 ±15 | Blue channel (peak ~470nm; Ex: 430-495 nm, Em: 510-580 nM) | DNA |
| x1-m2 | | 470 ±15 | 558 ±11 | | |
| x2-m2 | Green | 520 ±10 | 558 ±11 | | |
| x2-m3 | | 520 ±10 | 586 ±10 | | |
| x3-m3 | Yellow | 550 ±11 | 586 ±10 | | |
| x3-m4 | | 550 ±11 | 623 ±14 | | |
| x4-m4 | Orange | 580 ±10 | 623 ±14 | | |
| x4-m5 | | 580 ±10 | 682 ±14 | | |
| x5-m5 | Red | 640 ±10 | 682 ±14 | Red channel (peak ~635nm; Ex: 600-635 nM, Em: 665-720 nM) | |
| x5-m6 | | 640 ±10 | 711 ± 12 | | RNA |

**Supplement 1. QuantStudio Channel and RNA IQ Dye Overlap.** Overlapping/available RNA IQ blue channel wavelengths are highlighted in blue; Overlapping/available RNA IQ red channel wavelengths are highlighted in red.

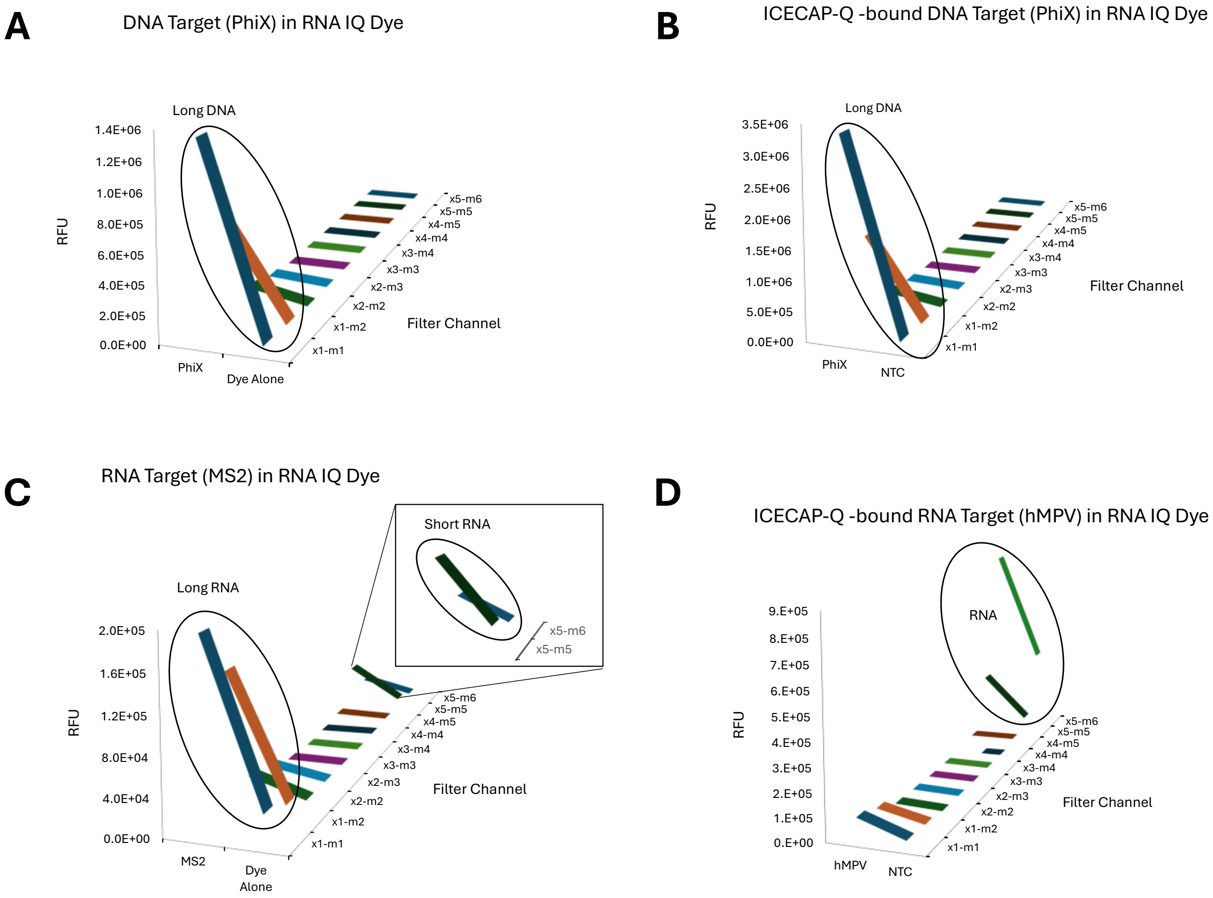


**Supplement 2. Raw Fluorescent Channel Comparison.** Data shown as Raw Fluorescent Units (RFU) separated by QuantStudio peak filters (x1-m1 to x5-m6). (A) DNA Target (PhiX) alone in RNA I. (B) Comparison QuantStudio raw fluorescent channels IDT PhiX crRNA data; positive = with PhiX target in triplicate; negative = water NTC in singlet. (C) Target (MS2) alone in RNA IQ Dye. (D) Comparison QuantStudio raw fluorescent channels for IDT hMPV crRNA data; positive = with hMPV target in triplicate; negative = water NTC in singlet.
